# Decomposing pupil-linked arousal across timescales reveals distinct relationships with performance

**DOI:** 10.64898/2026.12.11.773228

**Authors:** Sean D. van Mil, Margot C.E. Steijger, Stijn A. Nuiten, Jan Willem de Gee, Timo Stein, Johannes J. Fahrenfort, Simon van Gaal

## Abstract

Performance is often observed to peak at intermediate levels of arousal, known as the Yerkes-Dodson law. Although observed across a range of tasks and modalities, positive linear relationships between arousal and performance have also been reported. We propose that part of this variability arises from which timescales of arousal are considered. Pupil size, indexing arousal, is known to fluctuate over seconds, but at the same time may drift across experimental blocks lasting several minutes. These fluctuations at different timescales may reflect distinct underlying (neuromodulatory) processes and relate to performance in different ways. Here we provide evidence for this idea during auditory discrimination (*N* = 99), when isolating arousal timescales by filtering the pupil signal. The lowpass-filtered (10 Hz) pupil signal showed significant positive linear and negative quadratic (but not inverted U) relationships with perceptual sensitivity. In contrast, isolating block-level trends (“ultraslow fluctuations”) through lowpass filtering (0.01 Hz) only revealed a positive linear relationship, consistent with a shared drift in pupil size and performance as fatigue increases and performance declines over several minutes. Removing these block-level drifts, on the other hand, revealed an inverted U, and across filter settings negative curvature depended on retaining the “infraslow” pupil fluctuations (in the 10–100 s range; 0.01–0.1 Hz). These results suggest that the Yerkes-Dodson law does not apply uniformly across timescales of pupil-linked arousal, and that it might express most clearly in the infraslow range.

## Introduction

Throughout our day, sensory input impinges on a brain whose ongoing activity fluctuates from moment to moment (McGinley, David, & McCormick, 2015; Raut et al., 2021). This spontaneous activity waxes and wanes and modulates the processing of external stimuli through changes in cortical excitability (He & Zempel, 2013; McCormick, Nestvogel, & He, 2020; Renart & Machens, 2014; Waschke, Tune, & Obleser, 2019; Wu, Podvalny, Levinson, & He, 2024). A key player in orchestrating such brain-wide activity fluctuations is arousal. Despite different views of what ‘arousal’ exactly is (Grujic, Polania, & Burdakov, 2024; Sabat, de Dampierre, & Tallon-Baudry, 2025), it is increasingly recognized as a multidimensional, regulatory process unfolding over different timescales, from seconds, to minutes and even hours (Raut et al., 2025). It induces changes in behavioral state, and allows organisms to dynamically adapt to a changing environment. Pupil size at constant luminance is one of the most widely used non-invasive indices of arousal (Gilzenrat, Nieuwenhuis, Jepma, & Cohen, 2010; McGinley et al., 2015), often referred to as pupil-linked arousal. It reflects the combined readout of multiple neuromodulatory systems acting on different timescales (Larsen & Waters, 2018; Reimer et al., 2016; van Gaal, Beerendonk, Donner, & de Gee, 2026), such that faster arousal fluctuations may be superimposed on slower ones, all reflected in the temporal dynamics of the pupil timeseries. Whether different arousal-fluctuation timescales are distinctly related to behavior has, to our knowledge, not been tested directly.

A well-known formulation of how arousal couples to behavior is the Yerkes-Dodson law, which holds that performance peaks at intermediate levels of arousal (Yerkes & Dodson, 1908). Reported relationships between pupil-linked arousal and performance, however, vary considerably across studies. Aggregating data across modalities and task types, Beerendonk et al. (2024) found a robust negative quadratic relationship between prestimulus pupil size and perceptual sensitivity, which they interpreted as an inverted U. This relationship persisted, and shifted along the pupil axis, under pharmacological upregulation of noradrenaline (Beerendonk et al., 2025). Other studies found either a similar quadratic relationship, but one that flattened rather than declined at higher arousal (van Kempen et al., 2019), or positive linear relationships (Murphy, Vandekerckhove, & Nieuwenhuis, 2014; Ruuskanen & Mathôt, 2026; van den Brink, Murphy, & Nieuwenhuis, 2016; for hit rate, Podvalny, King, & He, 2021). This heterogeneity may partly reflect which timescales of arousal fluctuation are captured by a given analysis. In both pupillometry and neuroimaging, arousal-related changes evolving over slower timescales have been shown to shape relationships measured at faster ones. For example, van den Brink et al. (2016) found that linear pupil-performance relationships across a sustained attention task became quadratic once time-on-task effects — the overall vigilance reduction across a block or session of the experiment — were controlled for. Gu, Han, and Liu (2019) raised a similar point for resting-state fMRI, arguing that arousal fluctuations modulating both brain signals and behavior can produce associations between them, and recommended either removing or deliberately retaining this shared component, depending on the research question.

Time-on-task effects are mirrored in the pupil by a gradual decline in baseline pupil size, unfolding over several minutes of a task (as reported in, e.g., Claeys, Ruuskanen, & Mathôt, 2026; Kaakinen & Simola, 2020; Ruuskanen & Mathôt, 2026; Unsworth & Robison, 2016; van den Brink et al., 2016) and, depending on task or experiment design, by a parallel decline in performance. This has a practical consequence for pupil size analysis: if pupil and performance drift together over a session, an analysis relating them across that session will partly reflect their shared slow trend, which can impose an apparent monotonic relationship and mask a non-monotonic one at faster timescales. While the slower, time-on-task component of arousal has clear behavioral consequences (e.g., vigilance decrement), fluctuations at faster timescales have also been linked to the organization of brain activity and behavior. Separating physiological fluctuations by timescale, previous research showed that the amplitude and phase of fluctuations within specific frequency bands track behavioral performance (Monto, Palva, Voipio, & Palva, 2008; J. M. Palva & Palva, 2012; Sihn, Kim, & Kim, 2026), arousal (Raut et al., 2025) and the amplitude of faster cortical rhythms (Väyrynen et al., 2023). Notably, these effects are frequency-specific, suggesting that the relationship between such spontaneous fluctuations in electrophysiology and behavior depends on the timescale considered. A similar timescale specificity has recently been reported for the pupil. Yamashita, Terashima, Yoneya, Maruya, and Kumada (2026) found that the direction of baseline pupil change over approximately 10 s most clearly predicted response speed. Together, these observations raise the possibility that the relationship between arousal and performance likewise differs across arousal timescales.

In the current study we investigated this question. Specifically, we tested whether the shape of the pupil-linked arousal-performance relationship depends on the timescale of the arousal fluctuation. To do so, we measured pupil size (a proxy for arousal) continuously during an auditory discrimination task and related pupil size fluctuations at different timescales to performance (*N* = 99 after participant exclusion). To anticipate our results, we found different pupil-performance relationships depending on the investigated timescale. At the slowest frequencies (*<* 0.01 Hz), we observed a linear arousal-performance relationship, potentially reflecting shared time-on-task drift associated with overall fatigue. Once this ultraslow trend was removed, an inverted U emerged in the infraslow range (0.01–0.1 Hz). Critically, across filter settings, reliable negative curvature was only observed when the infraslow range was retained, and not when only faster fluctuations (*>* 0.1 Hz) remained. Together, these results suggest that ultraslow time-on-task drift can drive an apparent linear arousal-performance relationship, and that, within the present design, the inverted U depends on infraslow fluctuations in pupil-linked arousal.

## Methods

### Participants

Participants were recruited from the University of Amsterdam via the online recruitment platform (lab.uva.nl). Inclusion criteria were (1) fluency in English; (2) age between 18 and 30 years; (3) no self-reported hearing impairments; (4) normal or corrected-to-normal vision; (5) not wearing rigid contact lenses. The study was approved by the local Ethics Committee of the University of Amsterdam (FMG-5006). Participants received research credits or monetary compensation (€30) for their participation. Data were collected in two datasets (dataset 1: *n* = 50; dataset 2: *n* = 72). Of these, 23 participants did not complete the experiment or were excluded during testing (dataset 1: *n* = 10, dataset 2: *n* = 13), due to staircase failures (*n* = 7), chance-level task performance (*n* = 2), technical issues (*n* = 5), insufficient pupil data quality (*n* = 4) or withdrawal from the study (*n* = 5). Data from these participants were excluded before performing the analysis, leaving a final *N* = 99 (dataset 1: *n* = 40; dataset 2: *n* = 59) for analysis.

### Procedure

All participants gave written informed consent after the study procedures had been explained to them. Eye dominance was determined using the Miles test (Miles, 1930). A thoraco-abdominal PVDF effort belt (Model 5527, Braebon Medical Corporation, Kanata, ON, Canada) was fitted around the participant’s waist to capture breathing, and electrodes for heart rate measurement were placed underneath each collarbone (2 ×) and on the back of the neck (2 ×) (not analyzed here). Participants sat 80 cm from a gray computer screen (69 × 39 cm, 60 Hz, 1920 × 1080 pixels) displaying task instructions and a black fixation cross (Thaler, Schütz, Goodale, & Gegenfurtner, 2013) in the center of the screen throughout the rest of the task. The session consisted of practice trials (until 10 consecutive correct responses), a staircasing block (see staircasing), and main task blocks. During blocks, participants’ heads were stabilized with a chinrest with forehead-mount, placed 80 cm from the monitor, to minimize within-block movements. Between blocks participants were allowed to take short breaks, after which a 5-point calibration was performed to minimize the impact of between-block differences in head positioning. The experiment took place in a dimly lit and sound-isolated room. Auditory stimuli were presented binaurally, through stereo speakers (dataset 1) and over-ear headphones (SR 97, Vivanco GmbH, Tutzing, Germany) (dataset 2). The task was programmed in Python 2.7 using PsychoPy (Peirce, 2007), adapting in-house scripts from Beerendonk et al. (2024).

### Behavioral task

Participants discriminated between auditory tones of high (350 Hz) and low (300 Hz) frequency, each pseudorandomly presented with 50% chance and equal quantity. Tones were pure sine waves and were presented simultaneously with dynamic background noise. Noise consisted of temporally orthogonal ripple combinations (TORCs; Atiani, Elhilali, David, Fritz, & Shamma, 2009; McGinley et al., 2015) and was present on every trial. Noise intensity was kept constant throughout the experiment, measured to be 61.1 dB (following Beerendonk et al., 2024) using a precision sound level meter (Model NA-27, Rion Co., Ltd., Tokyo, Japan). Target tone intensity was modified to achieve the desired difficulty level for each participant. To obtain the target difficulty level, for each participant target tone volume was initially estimated using a staircasing procedure aimed at either 70% or 90% accuracy (see Staircasing Procedure). Additionally, volume adjustments between blocks were allowed if performance deviated too far from target performance (5% adjustment in case of ±5–10% deviation; 10% adjustment in case of *>* 10% deviation). In case of strong deviation, manual adjustments were made as well.

On each trial, participants reported their perceptual decision and their confidence (low or high) simultaneously by pressing one of four keys (‘A’, ‘S’, ‘K’ or ‘L’). The outer keys (‘A’ and ‘L’), indicated with green stickers, always represented high confidence and the inner keys (‘S’ and ‘K’), indicated with red stickers, always represented low confidence. Whether the left pair (‘A’ and ‘S’) or the right pair (‘K’ and ‘L’) corresponded to the high frequency tone was counterbalanced across participants. Confidence reports were not analyzed in the current study.

Each trial comprised four phases: (1) a 600 ms baseline interval; (2) a 500 ms stimulus interval, in which the target tone and noise were presented; (3) a response interval, lasting until response, up to 1500 ms; and (4) an inter-trial interval drawn from a uniform distribution between 0 and 400 ms (see **Fig. 1A**). Trials on which no response was given proceeded to the inter-trial interval after the response deadline. The fixation cross turned red if a response was made before the end of stimulus presentation or after the response deadline had passed.

**Figure 1:**
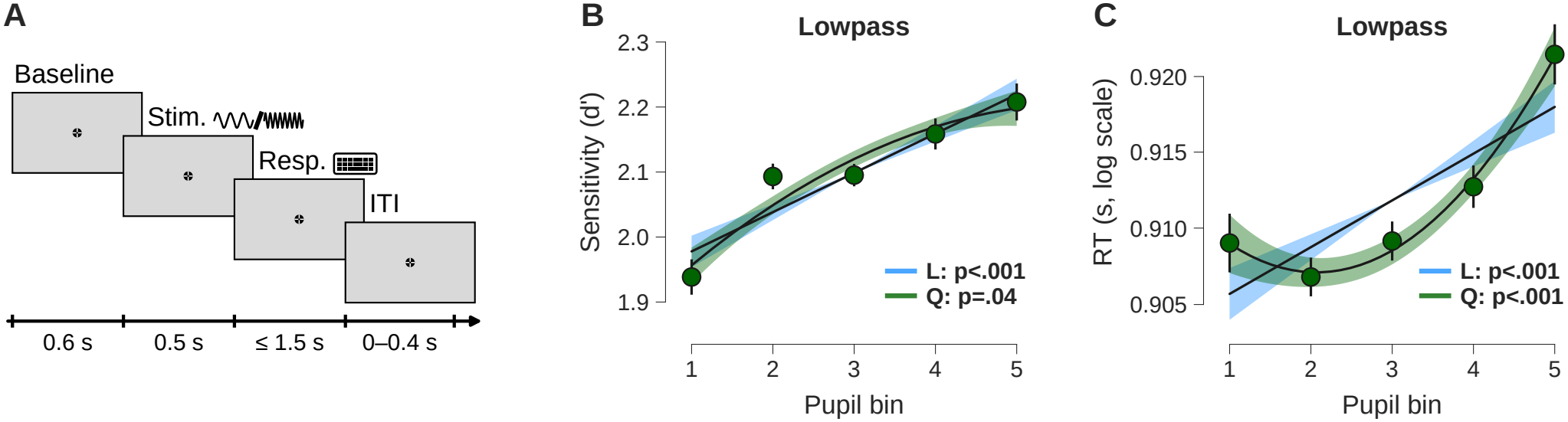
Temporal structure of trial and pupil-performance relationship. **(A)** Trials started with a 600 ms baseline period, followed by 500 ms of stimulus presentation (300 or 350 Hz pure sine wave), a response period (up to 1.5 s) and an inter-trial interval (ITI) between 0 and 400 ms. **(B)** Mean of the per-participant polynomial fits relating prestimulus pupil size, discretized into quintiles, to perceptual sensitivity (*d’*). Pupil data are lowpass filtered at 10 Hz. Shading and error bars reflect the within-participant standard errors of the mean. **(C)** As in (B), for reaction time (RT). RTs were recorded from stimulus offset and referenced to stimulus onset by adding the stimulus duration (500 ms). Fits and tests were performed on log-transformed RTs; the y-axis shows the corresponding RT in seconds on a log scale.

#### Staircasing procedure

At the start of each session (or condition block in the first dataset), performance was titrated to 70% or 90% accuracy to create the difficult and easy conditions. This was done using a weighted up/down adaptive procedure (Kaernbach, 1991). Tone volume was decreased after correct responses and increased after incorrect ones, with the up/down step ratio set to converge on the target accuracy level. The procedure used two phases: a coarse phase with a bigger step size (0.01) that terminated after four behavioral reversals (incorrect → correct or vice versa), followed by a fine phase with a smaller step size (0.005) that terminated after 40 reversals or after a total of 200 trials. Tone volume was limited to the range [0.005, 0.2] and started at 0.15. Finally, the threshold was calculated as the mean tone volume in the 40 fine-phase reversals. Staircase convergence was visually assessed and in case of bad convergence a second iteration was run using the previous threshold estimate as starting point. Stimuli and trial structure were identical across staircase and the main task, except that no confidence report was required and trials lasted until response, instead of max 1.5 s.

The two datasets used the same task but differed in session structure and block length. For the first dataset, participants took part in one experimental session of approximately 1 hour and 45 minutes. During this session, four consecutive 150-trial blocks (lasting approximately 6 minutes) of each difficulty level were performed resulting in 1200 trials in total. Order of difficulty level was counterbalanced across participants. For the second dataset, participants performed two experimental sessions of approximately 1 hour and 30 minutes each. Sessions were separated by a maximum of 10 workdays (*M* = 4.97, *SD* = 4.34). Each session consisted of five 200-trial blocks (lasting approximately 8 minutes), resulting in 2000 trials in total. Order of difficulty level was again counterbalanced across participants. Note that the analyses of the current study were performed on aggregated data from two datasets and that the results related to task difficulty and confidence will be reported elsewhere. Here, we note only that in both bandpass and lowpass data there was no evidence that the pupil-performance relationship differed between easy and difficult conditions for the quadratic coefficient (BP: mean difference = 0.006, 95% CI [-0.018, 0.031]; *t* (98) = 0.52, *p* =.61, *d*_*z*_ = 0.05; LP: mean difference = -0.011, 95% CI [-0.035, 0.012]; *t* (98) = -0.96, *p* = .34, *d*_*z*_ = -0.10) or the linear one (BP: mean difference = 0.003, 95% CI [-0.024, 0.031]; *t* (98) = 0.24, *p* = .81; LP: mean difference = -0.025, 95% CI [-0.060, 0.010]; *t* (98) = -1.40, *p* = .17; differences are easy minus difficult).

### Eye-tracking acquisition

Gaze position and pupil size of the dominant eye were recorded at 500 Hz using an EyeLink 1000 eye tracker (SR Research Ltd., Ottawa, ON, Canada). A 5-point calibration and validation was performed at the start of every block. Participants were instructed to fixate on the fixation cross throughout the block and minimize blinks and head movement.

### Data processing

#### Pupil preprocessing

Pupil data were preprocessed following our previous work (Beerendonk et al., 2024), using Python, the hedfpy toolbox and in-house scripts. Briefly, blinks were detected and linearly interpolated, after which the interpolated timeseries was filtered with third-order Butterworth filters to obtain a lowpass-filtered (LP; 10 Hz) and a bandpass-filtered (BP; 0.01-10 Hz) signal. The LP cutoff of 10 Hz followed Beerendonk et al. (2025) and removes fluctuations faster than changes in pupil size can occur. The highpass (HP) cutoff of 0.01 Hz approximates the slowest fluctuation our block length allows us to resolve (an 8-minute block spans fewer than five cycles at 0.01 Hz). Blink and saccade responses were estimated per participant through finite impulse-response deconvolution and regressed out (Knapen et al., 2016). Pupil size was z-scored within each block. For each trial, the baseline pupil size was defined as the mean preprocessed pupil size in the 500 ms preceding stimulus onset.

An HP cutoff around 0.01 Hz is common in pupillometry (Raut et al., 2025; van Kempen et al., 2019), typically to remove slow drift, but is often applied without further motivation. Here we treat the choice of filter as an analysis variable rather than a fixed preprocessing step.

#### Frequency decomposition and timescale-specific analyses

In order to investigate whether the shape of the pupil-performance relationship expresses differences across frequency ranges, we repeated analyses for a grid of bandpass-filter settings [HP: 0.01, 0.025, 0.05, 0.1, 0.25, 0.5, 1; LP: 10, 5, 2.5, 1, 0.5, 0.25, 0.1, 0.05, 0.025], yielding 42 frequency bands. Highpass cutoffs above 1 Hz were not included *a priori*, as these frequencies fall outside the relevant range for tonic pupil fluctuations. For each filter combination, the full preprocessing pipeline was rerun from the raw data.

#### Isolating ultraslow fluctuations

To isolate the slowest component of the pupil signal, the preprocessing pipeline was run again from the raw data with an LP filter at 0.01 Hz, retaining predominantly fluctuations with periods longer than 100 s. Of note, we did not subdivide this low range further as the limited block length did not allow frequencies below 0.01 Hz to be reliably separated from one another. Trial exclusion, binning and the polynomial regressions (see Statistical comparisons) were then repeated on this signal to characterize the pupil-performance relationship when only ultraslow fluctuations were considered.

#### Trial exclusion and binning

In total, data of *N* = 99 participants were included in the analysis, comprising 166,000 trials (dataset 1 = 48,000; dataset 2 = 118,000). Five blocks were not collected (5 × 150 trials) due to technical difficulties. Across the remaining trials, we excluded 4,642 trials (2.80%) because (1) it was the first trial of that block (0.55%) (de Gee, Kloosterman, Braun, & Donner, 2025); (2) the response occurred before stimulus offset (too early; 0.93%) or *>* 1.5 s after stimulus offset (too late; 0.77%); (3) there was no raw pupil size signal in the entire prestimulus window (0.53%); (4) mean prestimulus pupil size deviated more than 3.5 *SD* from the block mean (0.24%). Exclusion categories were not mutually exclusive, so individual percentages sum to more than the total. The outlier count was computed on the LP signal and varied minimally across filter settings. Following trial exclusion, remaining trials were discretized into quintiles based on average prestimulus pupil values, separately within each block. After binning, per participant and pupil bin we calculated the dependent variables: perceptual sensitivity (Signal Detection Theoretic’s *d’* ; Green & Swets, 1966) and log-transformed response time (RT), expressed relative to stimulus onset.

#### Pupil and performance change across a block

To characterize how pupil size and performance evolve over the course of a block we fitted a line to the timeseries of each. For pupil size, we fitted a linear slope per participant, session and block to the continuous preprocessed, z-scored pupil timeseries. The resulting slope was transformed from z per sample to z per minute by multiplying with the sampling rate (500 Hz) and by 60. For performance, we calculated the proportion correct using a sliding window of 20 trials in steps of 5 trials. We fitted a line to window-wise values, which yielded one slope per participant per session per block. Window positions were converted from trial number to time in block using the nominal trial duration, so that performance slopes, like pupil slopes, were expressed per minute. Slopes were averaged across blocks within a participant to obtain per-participant values.

### Statistical comparisons

All analyses were performed in Python 3.7 using NumPy (1.21.6), SciPy (1.7.3) and statsmodels (0.13.2). Relationships between pupil size and performance were analyzed in two stages: parameters were estimated per participant and then tested at the group level. Unless stated otherwise, tests were two-tailed with α = .05. For each test, we report the group mean of the per-participant estimates with its 95% confidence interval, the test statistic, the *p*-value and Cohen’s *d*_*z*_ (the mean divided by the standard deviation of the per-participant estimates) as effect size. In figures, error bars and shading reflect within-participant standard errors, obtained by subtracting each participant’s mean across bins before computing the standard error (Cousineau, 2005).

#### Polynomial regressions

To characterize the shape of the pupil-performance relationship, we performed polynomial regression per participant on the five bin-wise values, with bin index as predictor. Using ordinary least squares, we separately fitted a first-order model *y* = β_0_ + β_1_*x* and a second-order model *y* = β_0_ + β_1_*x* + β_2_*x*^2^. The linear coefficient, extracted from the first-order model, tested for an overall monotonic trend; the quadratic coefficient, extracted from the second-order model, tested for curvature beyond that trend. Linear coefficients were tested against zero using two-tailed one-sample *t*-tests. Quadratic coefficients were tested one-tailed in the predicted direction (following Beerendonk et al., 2024): negative for *d’* (concave, consistent with an inverted U) and positive for RT (convex, consistent with a U).

*Testing for non-monotonicity* - A significant negative quadratic coefficient does not per se imply an inverted U-shape, as it also arises from a decelerating monotonic increase. To test specifically for a directional reversal in the relationship (inverted U-shape for *d’*, U-shape for RT), we applied the two-lines test (Simonsohn, 2018), using the approach of van Kempen et al. (2019). For a given split of the five pupil bins, we fit a straight line to both the lower and upper bin segments. The relationship was classified as (inverted) U-shaped only if the two segment slopes were both significant and of opposite sign. As the point of reversal may vary, we tested three splits in the following order: the first three bins vs. the last two, the first two vs. the last three, and the first two vs. the last two (omitting the middle bin). We stopped at the first split satisfying the opposite-sign criterion. Segment slopes were computed per participant and tested against zero on the group level using a two-tailed one-sample *t*-test, applying a Bonferroni-corrected threshold of α = .0167 (.05 across three splits). Of note, we used two-tailed tests here to set a more stringent criterion for an inverted U-shape.

*Comparing relationships between filtered signals* - To compare the pupil-performance relationship between two versions of the pupil signal (e.g., LP vs. BP), we assessed their interaction by testing the difference in respective polynomial coefficients (Nieuwenhuis, Forstmann, & Wagenmakers, 2011). Per-participant linear and quadratic coefficients of the two fits were compared with paired *t*-tests. Reported differences reflect the first-mentioned minus the second-mentioned analysis (e.g., LP − BP; full − reduced dataset).

*Frequency grid* - For each of the 42 frequency bands, the group-level quadratic coefficient was tested as described above, yielding one *t*-value per cell of the HP × LP grid (**Fig. 3H**). Again, negative values indicated negative curvature. Significance was corrected for multiple comparisons across all 42 bands using the Benjamini-Hochberg false discovery rate (FDR) procedure and was marked in the resulting heatmap for visualization purposes.

*Change across a block* - Per-participant pupil and performance slopes were tested against zero with one-sample *t*-tests, and pupil slopes were compared between the LP and BP signals with a paired *t*-test.

## Results

### The LP pupil-performance relationship is monotonic, not inverted U

We first modeled the relationship between prestimulus pupil size and performance using the LP-filtered pupil signal (10 Hz cutoff, removing measurement noise faster than physiological pupil changes). Linear coefficients were significantly positive (mean β_1_ = 0.060, 95% CI [0.036, 0.084]; *t* (98) = 5.01, *p <*.001, *d*_*z*_ = 0.50), and the quadratic coefficient was significantly negative (mean β_2_ = -0.011, 95% CI [-0.023, 0.002]; *t* (98) = -1.73, *p* = .043 one-tailed, *d*_*z*_ = -0.17; **Fig. 1B**). However, a negative quadratic coefficient does not equal evidence for an inverted U, as it can also arise from a decelerating monotonic increase. To adjudicate between these possibilities, we applied the two-lines test (Simonsohn, 2018), which revealed that all segment slopes were positive, without a reversal in any partition (first three bins: *b* = 0.155, *t* (98) = 5.33, *p <* .001; last two bins: *b* = 0.056, *t* (98) = 3.01, *p* = .003). In other words, the pupil-performance relationship was positive and monotonic, but it flattened at higher pupil sizes. Complementary results were found for RT, rising at higher pupil size but remaining flat at lower and middle sizes (**Fig. 1C**; final segment *b* = 0.0067, *t* (98) = 4.66, *p <* .001; initial segment *b* = 0.0001, *t* (98) = 0.05, *p* = .96).

### Pupil size and performance decline over the course of a block

The lowpass relationship was dominated by a positive linear component. As co-occurring time-on-task changes in pupil size and performance can produce such linear associations (van den Brink et al., 2016), we characterized how pupil size and accuracy evolved within a block. As shown in **Fig. 2A** and **D**, both measures displayed a within-block decline. In other words, as the block progressed, both pupil size and performance fell, with pupil size in particular dropping steeply early in the block. To quantify this, we fitted a line to each block and averaged the obtained slopes within participants. For pupil size, we fitted to the continuous, preprocessed, z-scored signal; for performance, which is binary, we fitted to the rolling average of accuracy over trials (Methods). As can be seen in **Fig. 2B** and **E**, most participants displayed a negative slope for both pupil size (93/99, 93.9%, *M* = -0.237 z/min, *SD* = 0.140) and performance (80/99, 80.8%, *M* = -0.021 proportion correct/min, *SD* = 0.025). A one-sample t-test against zero on the per-participant slopes supported a significantly negative relationship in both cases (pupil: *t* (98) = -16.79, *p <* .001, *d*_*z*_ = -1.69; performance: *t* (98) = -8.21, *p <* .001, *d*_*z*_ = -0.83). Highlighted traces in **Fig. 2B** and **E** show representative individual traces at differing slopes.

**Figure 2:**
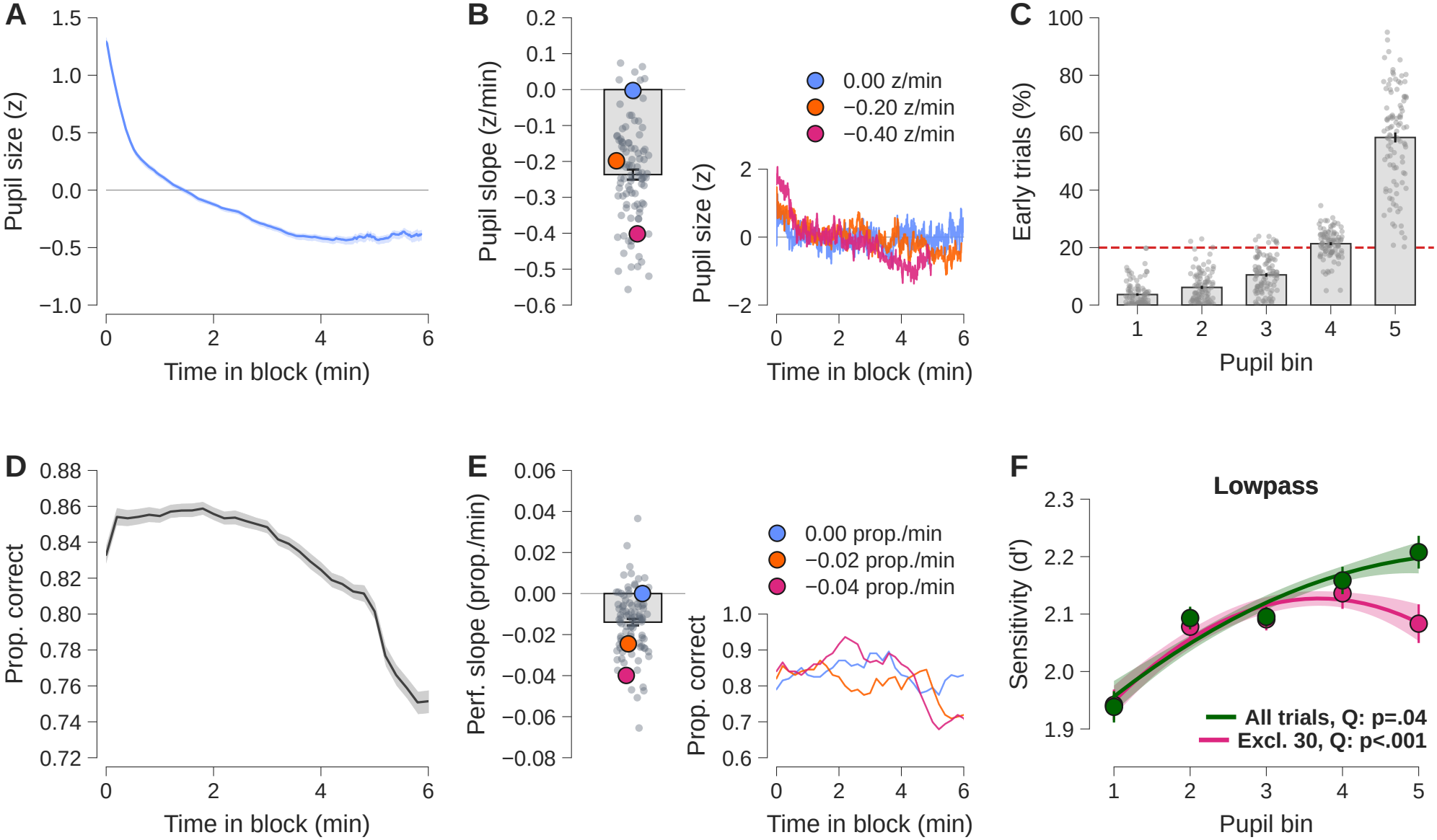
Block-level temporal dynamics of pupil size and performance and their impact on binning and fitting procedures. **(A)** Within-block pupil size (lowpass filtered, 10 Hz), averaged across participants. Traces are shown up to approximately the duration of a block in dataset 1, beyond which only dataset 2 contributed. Shading indicates ±1 standard error of the mean. Reported slopes were fitted to each participant’s full block duration. **(B)** Per-participant pupil slopes across a block (z/min), shown as a bar plot (mean ±1 standard error of the mean) with individual participants overlaid (left) and three example traces spanning the range of decay rates (right). **(C)** Percentage of the first 30 trials of a block falling in each pupil bin, per participant (dots) and group mean ±1 standard error of the mean (bars). Dashed line marks chance level (20%) given quintile binning. **(D)** Proportion correct over the course of a block, computed in a rolling average of 20 trials (step size 5) and averaged across blocks and participants. Time is derived from the nominal trial rate. Shading indicates within-participant standard errors of the mean. **(E)** As in (B), for performance. **(F)** Perceptual sensitivity (*d’*) as a function of prestimulus pupil bin (lowpass 10 Hz), before (green) and after (pink) excluding the first 30 trials of each block. Lines show the mean of the per-participant quadratic fits. Bin edges were taken from the full dataset so that each bin spans the same pupil range in both analyses. See Supplementary Fig. S1A for the equivalent analysis with edges recomputed within the reduced dataset, and Supplementary Fig. S1C for the mean trial position per pupil bin.

This shared decline affects the estimated pupil-performance relationship because both signals share a systematic trend across the block. This is reflected in the pupil binning outcome: the highest bins are disproportionately populated by trials from early in the block, which also tend to have higher accuracy. This could, at least partly, explain the observed linear component in the pupil-performance relationship, which may be superimposed on a relationship at faster timescales that need not take the same form.

We first confirmed that the highest bins were disproportionately represented by early-block trials by expressing the proportion of trials (out of the first 30) that fell in each pupil bin. As shown in **Fig. 2C**, across participants (aggregated block-level data), the first 30 trials of each block were concentrated in the highest pupil bins. Their share increased from 3.7% in bin 1 to 58.4% in bin 5, well above the chance level of 20%. The mean within-block trial position of all trials per bin provides complementary evidence, as it reflects the full block rather than only its onset. Trial position decreased monotonically with pupil bin (bin 1: 118, bin 2: 106, bin 3: 93, bin 4: 77, bin 5: 54; **Supplementary Fig. S1C**), indicating that the relationship between trial position and pupil size extended across the whole block.

If early-block trials drive the positive component, excluding them should strengthen the pupil-performance curvature. **Fig. 2F** shows that refitting polynomials after excluding the first 30 trials of each block turned the quadratic coefficient substantially more negative (mean β_2_ = -0.025, 95% CI [-0.039, -0.011]; *t* (98) = -3.46, *p <* .001 one-tailed, *d*_*z*_ = -0.35), and significantly more so compared to the full dataset (mean difference = 0.014, 95% CI [0.003, 0.025]; *t* (98) = 2.61, *p* = .011, *d*_*z*_ = 0.26). As expected, the largest change occurred in the highest pupil bin. The two-lines test, however, still found no reliable reversal point (first two bins *b* = 0.146, *t* (98) = 5.13, *p <* .001; later segments not reliably different from zero). Early trial exclusion thus sharpened the deceleration, but did not by itself reveal an inverted U. The sharpened deceleration held when bins were recomputed within the pupil size range of the reduced dataset, at the cost of the highest bin spanning lower pupil sizes than with the original bin edges, but the quadratic coefficient no longer differed reliably from the full dataset (**Supplementary Fig. S1A**).

### Isolating the block-level (ultraslow) pupil fluctuations dissociates the pupil-performance relationship

If the positive linear component of the pupil-performance relationship is (partly) carried by a slow block-level pupil size decline, removing it should change the shape of the recovered relationship and expose any relationship associated with faster timescales. To test this, we re-analyzed the data after BP filtering the pupil signal to remove the ultraslow block-level trend (see Methods). **Fig. 3C** shows that BP filtering largely removed the group-averaged pupil decline across the block (*M* = -0.012, *SD* = 0.010 z/min), with slopes significantly shallower than in the LP signal (mean difference = -0.224 z/min, 95% CI [-0.252, -0.197]; *t* (98) = -16.27, *p <* .001, *d*_*z*_ = -1.64).

**Figure 3:**
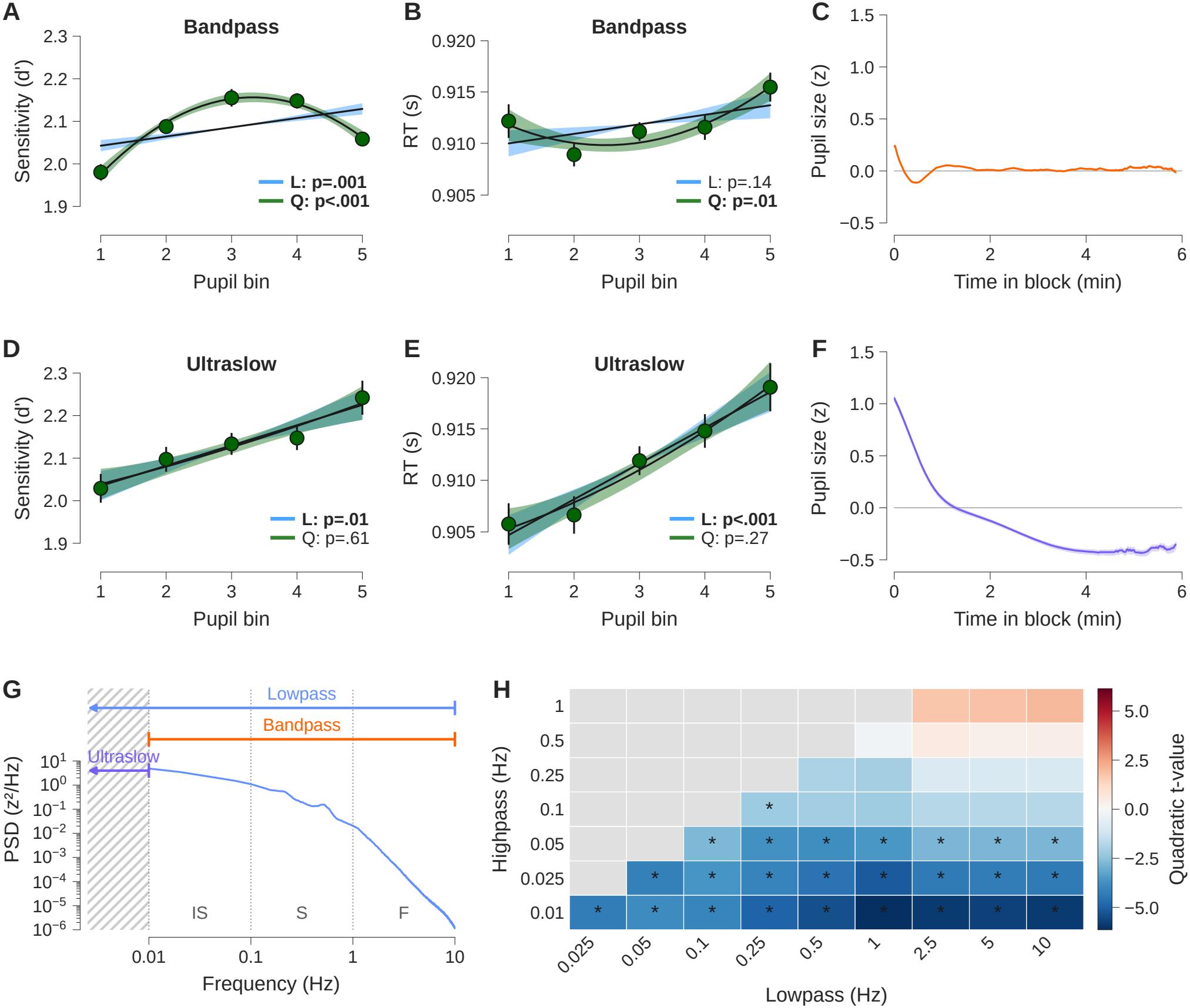
Dissociating the ultraslow from the infraslow frequency range shows different pupil-performance relationships. **(A)** Mean of the per-participant polynomial fits relating prestimulus pupil bin to perceptual sensitivity (*d’*), for bandpass-filtered pupil data (0.01–10 Hz). Shading and error bars reflect within-participant standard errors of the mean. **(B)** As in (A), for reaction time. Fits and tests were performed on log-transformed RT (see Fig. 1C); the y-axis shows the corresponding RT in seconds. **(C)** As in Fig. 2A, for bandpass-filtered pupil data (0.01–10 Hz). Bandpass filtering significantly attenuates the pupil decay. **(D)** As in (A), for an ultraslow lowpass filter (0.01 Hz), showing a linear relationship. **(E)** As in (B), for the ultraslow lowpass filter (0.01 Hz). **(F)** As in Fig. 2A, for a lowpass filter at 0.01 Hz, isolating the ultraslow frequencies, which retains the block-level decay. **(G)** Grand-mean power spectral density of the lowpass-filtered pupil signal. Spectra were estimated using Welch’s method (Hann-window segments of 100 s, 50% overlap, mean removed), first averaged within and then across participants. Shading indicates ±1 standard error of the mean across participants. Horizontal bars indicate the frequencies retained by each filter: lowpass (*<* 10 Hz), bandpass (0.01–10 Hz) and ultraslow (*<* 0.01 Hz); arrows indicate that the lowpass and ultraslow signals extend below the plotted range. The hatched area marks frequencies below 0.01 Hz, which are present in the signal but cannot be separated from one another with the present block length. Letters mark the infraslow (IS; 0.01–0.1 Hz), slow (S; 0.1–1 Hz) and fast (F; 1–10 Hz) ranges. **(H)** Group-level quadratic coefficient of the polynomial fits of *d’* on prestimulus pupil size, for different combinations of filter cutoffs. For each combination, the full preprocessing pipeline was rerun. Color indicates the group-level *t*-value of the quadratic coefficient (blue: negative, i.e., concave curvature; red: positive, i.e., convex curvature). Asterisks mark bands whose coefficient is significantly negative (one-tailed), at *q <* .05 after Benjamini-Hochberg False Discovery Rate (FDR) correction across all 42 bands. Asterisks index departure from zero within each band and do not test differences between bands (Nieuwenhuis et al., 2011).

Correspondingly, mean trial position was now near-uniform across bins (bin 1: 93, bin 2: 88, bin 3: 86, bin 4: 88, bin 5: 92; **Supplementary Fig. S1D**). We preferred BP filtering over linear detrending (e.g., linearly regressing out trial number), a common alternative, because the decline was steep early in the block and shallow later on. Linear detrending removed the average slope but not the curvature, resulting in an elevated pupil early in the block and introducing a rise toward the end of the block that was absent in the original signal (**Supplementary Fig. S1E**).

Polynomial regression on the BP signal revealed a strong negative quadratic relationship between prestimulus pupil size and perceptual sensitivity (*d’*) (mean β_2_ = -0.034, 95% CI [-0.045, -0.022]; *t* (98) = -5.85, *p <* .001 one-tailed, *d*_*z*_ = -0.59; **Fig. 3A**), significantly stronger than in the LP signal (mean difference = 0.023, 95% CI [0.009, 0.037]; *t* (98) = 3.23, *p* = .002, *d*_*z*_ = 0.33). Crucially, a clear inverted U was observed as the two-lines criterion was met: sensitivity rose across the first three bins (*b* = 0.087, *t* (98) = 5.37, *p <* .001, *d*_*z*_ = 0.54) and fell across the last two (*b* = -0.090, *t* (98) = -3.59, *p <*.001, *d*_*z*_ = -0.36). The relationship therefore reverses direction within the observed pupil range, showing a genuine inverted U rather than a decelerating increase. Because trial position was near-uniform across bins for the BP signal, unlike for the LP signal (**Supplementary Fig. S1C**), early trials did not concentrate in the highest bins, and the inverted U cannot be attributed to the impact of trial position on bin assignment (time on task). That this curvature emerges under both BP filtering and simple trial exclusion — one operating in the frequency domain, the other in the trial domain — argues against its being a filtering artifact such as edge effects or ringing. Still, the group-averaged BP trace shows a small transient at the start of the block (**Fig. 3C**), likely a filter edge artifact, though negligible compared to the LP signal. To verify that this did not impact the pupil-performance relationship, we repeated the analysis after excluding the first 30 trials of each block. In contrast to the same LP analysis, the quadratic component was essentially unchanged (mean β_2_ = -0.034, 95% CI [-0.047, -0.022]; *t* (98) = -5.63, *p <* .001 one-tailed, *d*_*z*_ = -0.57), and it did not differ from the full dataset (mean difference = 0.001, 95% CI [-0.006, 0.008]; *t* (98) = 0.27, *p* = .79;**Supplementary Fig. S1B**). RT showed a positive quadratic coefficient (mean β_2_ = 0.001, 95% CI [0.0002, 0.0017]; *t* (98) = 2.54, *p* = .006 one-tailed, *d*_*z*_ = 0.256; **Fig. 3B**) but did not meet the two-lines criterion for a U-shape.

Finally, we hypothesized that if the slow trend is what carries the positive linear pattern, then isolating it should reproduce that pattern in the absence of faster fluctuations. We therefore LP filtered the pupil signal at 0.01 Hz to retain only the ultraslow component. The relationship between pupil size and perceptual sensitivity was indeed positive and linear, with no evidence for a quadratic component (**Fig. 3D**; linear: mean β_1_ = 0.048, 95% CI [0.013, 0.082]; *t* (98) = 2.75, *p* = .007 two-tailed, *d*_*z*_ = 0.28, quadratic: mean β_2_ = 0.002, 95% CI [-0.013, 0.017]; *t* (98) = 0.29, *p* = .61 one-tailed, *d*_*z*_ = 0.03). RT likewise showed only a linear relationship, with slower responses at larger pupil sizes (**Fig. 3E**; linear: mean β_1_ = 0.0038, 95% CI [0.0017, 0.0059]; *t* (98) = 3.61, *p <* .001 two-tailed, *d*_*z*_ = 0.36, quadratic: mean β_2_ = 0.0003, 95% CI [-0.0008, 0.0014]; *t* (98) = 0.61, *p* = .27 one-tailed, *d*_*z*_ = 0.06). As expected, this signal retained the group-averaged block-level pupil decline (**Fig. 3F**). The two filters thus dissociate the pupil-performance relationship: the ultraslow component carries the positive linear relationship with sensitivity, while faster fluctuations carry the inverted U.

### Negative curvature depends on infraslow pupil fluctuations

Our BP cutoffs were motivated (see above), but other defensible cutoff choices might recover a different relationship. We therefore investigated whether negative curvature was confined to a specific frequency range, or if it was robust across a broad range of filter settings. This matters because the pupil signal has an aperiodic (1/f) power spectrum (as reported previously; Podvalny et al., 2021) and minor peaks superimposed (**Fig. 3G**), meaning power is spread across all frequencies examined, so no single band stands out as the obvious place to look. We therefore systematically varied the HP and LP cutoffs of the BP filter and repeated the full preprocessing pipeline and polynomial analysis for each combination. The heatmap in **Fig. 3H** displays the extracted group-level quadratic coefficient for each combination of HP and LP cutoffs, with asterisks indicating significant coefficients after applying FDR correction. Of the 42 bands tested, 25 showed a reliable negative quadratic coefficient. Significance was organized almost entirely by the HP cutoff. Specifically, every band with an HP cutoff at or below 0.05 Hz survived correction (24/24), one band with a 0.10 Hz cutoff survived, and no band with a cutoff at or above 0.25 Hz did. The LP cutoff, however, had little influence. At a given HP cutoff, the effect was largely unchanged across LP settings. The quadratic relationship therefore depends on whether the infraslow frequencies (0.01–0.1 Hz) of the pupil signal are retained rather than whether any particular upper frequency is included.

## Discussion

In the current study we investigated the relationship between prestimulus pupil-linked arousal and perceptual performance on an auditory discrimination task. We found that its shape depended on the timescale of the fluctuation included in the analyzed pupil signal. In the LP signal (*<* 10 Hz), which retains ultraslow and infraslow fluctuations, performance increased with pupil size in a positive but decelerating fashion, without a reversal of direction. An LP filter at 0.01 Hz, which isolates the slowest fluctuations (on the order of minutes), yielded a positive linear relationship. When these fluctuations were removed by BP filtering, the linear relationship disappeared and an inverted U emerged. Together, these results suggest that the linear component is carried by fluctuations slower than 0.01 Hz. Systematically varying the filter cutoffs further showed that negative curvature was only reliable when the infraslow range was retained.

Previous work offers indirect support for this conclusion. Van den Brink et al. (2016) found that baseline pupil size declined over the course of each block alongside performance, and that the linear relationship between baseline pupil size and performance became quadratic once a linear time-on-task regressor was included. Van Kempen et al. (2019) found that slower responses accompanied larger baseline pupil sizes, a relationship with significant curvature but no reversal (i.e., not U-shaped). After BP filtering (0.01–6 Hz), this relationship, including its quadratic component, was no longer significant, indicating that it was carried by fluctuations slower than 0.01 Hz. In both studies, a predominantly monotonic pupil-performance relationship thus appears to have been carried by slow fluctuations, although only van den Brink et al. (2016) reported the underlying block-level dynamics.

Our LP results partly align with this literature as response times related quadratically to pupil size, and sensitivity showed a quadratic component but without reversal at larger pupils (monotonic decelerating). The literature itself is mixed. Quadratic relationships have been reported for sensitivity (Beerendonk et al., 2024, 2025; del Agua, Nuiten, Zantvoord, Deco, & van Gaal, 2026; Nuiten, de Gee, Zantvoord, Fahrenfort, & van Gaal, 2024; Waschke et al., 2019) and response times or their variability (Barosan, van Gaal, Kashyap, Jurák, & Stein, 2026; Murphy, Robertson, Balsters, & O’Connell, 2011); others report predominantly linear relationships (Murphy et al., 2014), and some find both, depending on the outcome measure (de Gee et al., 2024; Podvalny et al., 2021). Moreover, an inverted U (or U in the case of RT) is sometimes inferred from bin means without a formal test (McGinley et al., 2015; Neske, Nestvogel, Steffan, & McCormick, 2019), and a significant quadratic term alone indicates curvature, not reversal. Whether performance actually declines beyond or before intermediate arousal has rarely been tested directly. Where it was, a quadratic component did not always reflect a reversal (Barosan et al., 2026; van Kempen et al., 2019).

One factor that may shape which pattern emerges is covariation of pupil size and performance over the course of a block (as observed here; see also Gaillard et al., 2021; Unsworth & Robison, 2016; Yamashita et al., 2024; for within-block pupil decline, see Ruuskanen & Mathôt, 2026). When both change systematically across a block, trial position becomes informative of pupil-bin membership, and the shared trend contributes to the binned relationship alongside faster fluctuations. When both decline, as here, this contribution is likely to be positive and predominantly monotonic, and, depending on its shape and magnitude relative to faster fluctuations, can obscure curvature at faster timescales. Nevertheless, this block-level trend reflects a genuine covariation at a slower timescale rather than a nuisance. Studies recovering an inverted U from LP data (Beerendonk et al., 2024, 2025; Podvalny et al., 2021) may therefore have had a less pronounced within-block decline in performance, in pupil size, or in both. We consider each in turn.

The extent to which pupil size and performance decline within a block likely depends on the experimental design. One factor that may contribute is task pace. Parasuraman (1979), for instance, observed sensitivity decrements in an auditory discrimination paradigm when stimuli were presented rapidly (every 2 s), but not at a slower rate (4 s). Human studies reporting quadratic pupil-performance relationships in auditory tasks have typically used slower-paced designs, with trials lasting approximately 5–9 s (Beerendonk et al., 2024; Waschke et al., 2019), whereas trials in our task lasted approximately 3 s. This comparison does not isolate task pace as the cause (quadratic relationships have also been reported in both faster- and slower-paced visual tasks; Beerendonk et al., 2024; Podvalny et al., 2021), but pace may partly account for the within-block decline observed here. Other design features may contribute as well, including block length, break structure, and the species or modality studied (Hulsey, Zumwalt, Mazzucato, McCormick, & Jaramillo, 2024; McGinley et al., 2015). Finally, time on task need not affect all outcome measures equally. Depending on the task and instructions, decrements might be expressed more strongly in sensitivity in some paradigms and in response times in others, which in turn could yield different time-on-task dynamics and thereby pupil-performance relationships across measures.

Evaluating how strongly within-block pupil decline actually differs between studies is challenging, largely because the relevant measure is rarely reported (though see Claeys et al., 2026; Murphy et al., 2011; Unsworth, Robison, & Miller, 2019). As with performance, it plausibly depends on design specifics that are not often described in enough detail to compare across studies. Examples are the length of the breaks, whether breaks are self-paced or of a fixed duration, and what participants (are allowed to) do during breaks. McLaughlin et al. (2023) reported that breaks involving physical movement or social interaction were followed by steeper declines in pupil size over the subsequent block, compared to passive breaks. In other words, the break elevates pupil-linked arousal above the sustained arousal level that is observed during task performance, possibly participants may even self-activate or motivate themselves for another block. In our protocol, experimenters checked in with participants and talked to them during breaks, which may have produced a steeper within-block pupil decline compared with experiments that had passive breaks or no breaks (e.g., Murphy et al., 2011). We cannot test this directly here, but early-block pupil decline seems common in pupil size datasets (see e.g., Claeys et al., 2026; Kopel et al., 2026; Martin, Whittaker, & Johnston, 2022; van den Brink et al., 2016). Establishing this, however, would require descriptive statistics of pupil size and performance within blocks across several experiments. We encourage reporting such descriptives as standard practice in this field.

Besides arousal, optical factors might also contribute to the sharp early-block pupil size decline. If participants look at more distant or dimmer surroundings during breaks, changing both viewing distance and retinal illuminance, their pupils would be enlarged on returning to the screen and constrict over the first trials of a block. Several considerations make this unlikely. First, both responses are relatively transient. The accommodative pupil response is largely complete within a second (Kasthurirangan & Glasser, 2005), and constriction in response to a change in luminance peaks after roughly one second, after which pupil size remains at a level set by the new luminance (Mathôt, 2018). Such re-adaptation would thus be complete within the first seconds of a block, whereas the observed decline unfolds over minutes (**Fig. 2A**). Second, the accommodative demand involved is small. Shifting gaze from a distant part of a modestly sized room to the screen likely produces only small pupil responses (Kasthurirangan & Glasser, 2005). Third, when refraction and pupil size were measured simultaneously while participants performed a cognitive task at different viewing distances, pupils dilated with mental effort at every distance, and the constriction caused by accommodating to a near target was too small to override this effort-related dilation (Kooijman et al., 2021). Accommodation therefore seems a minor influence relative to cognitively driven pupil changes. Fourth, participants fixated on the screen during eye-tracker calibration before the start of every block in our experiment and therefore any residual adaptation would largely have been absorbed before the first trial.

Rather than treating BP filtering as a step to be applied or omitted by convention, we recommend inspecting the data for substantial within-block trends in either measure, and letting that — together with the research question — determine whether a correction is warranted. Several approaches allow slow trends to be separated from the remainder of the pupil signal. To name a few, time-on-task can be regressed out linearly using trial number (Beerendonk et al., 2024; Ruuskanen & Mathôt, 2026; van den Brink et al., 2016; Waschke et al., 2019); early trials or the first block can be excluded (de Gee et al., 2024); a polynomial (Claeys et al., 2026) or exponential decay function can be fit per participant and the analysis performed on the residuals; or the signal can be BP filtered. Which approach is appropriate depends on the research question and on the shape of the trend in a given dataset. When the decline is nonlinear, as in the current dataset, linear detrending leaves residual structure within the block, whereas approaches that target the shape of the decline directly, such as parametric fits, address this more completely. Alternatively, as we do here, filtering by frequency can be performed.

Critically, the ultraslow component of the pupil size fluctuations is likely not mere noise to get rid of. If pupil size indexes arousal, and its within-block decline is not attributable to optical factors, then a pupil decline over the course of a block is itself an arousal signal of interest, likely reflecting fatigue, waning vigilance, or disengagement (Martin et al., 2022; McLaughlin et al., 2023; van den Brink et al., 2016). In fact, pupil fluctuations at different timescales may be governed by partly distinct processes. The neuromodulatory systems whose activity is reflected in pupil size, such as noradrenaline and acetylcholine (though the mix is broader, see Chintalacheruvu et al., 2026; van Gaal et al., 2026), operate over multiple timescales, both across and within systems. Noradrenergic activity spans phasic and tonic modes (Aston-Jones & Cohen, 2005; Totah, Neves, Panzeri, Logothetis, & Eschenko, 2018), and cholinergic signaling likewise operates on fast and slow timescales (Parikh, Kozak, Martinez, & Sarter, 2007). These systems also interact (e.g., Maheu, Donner, & Wiegert, 2025), and coordinated activity across them has been described in both sleep (Kjaerby et al., 2026; Teng, Maldonado Rodriguez, Wang, Chen, & Peng, 2025) and waking states (Larsen & Waters, 2018). Coordinated activity across systems is itself a timescale-structured phenomenon, further raising the possibility of band-specific dynamics.

Our results suggest that pupil fluctuations at different timescales should not be treated as interchangeable indices of arousal. The pupil signal contains fluctuations spanning ultraslow (*<* 0.01 Hz), infraslow (0.01–0.1 Hz), slow (0.1–1 Hz) and fast (*>* 1 Hz) ranges, similar to electrophysiological and BOLD signals (J. M. Palva & Palva, 2012). Although pupil activity exhibits approximately scale-free dynamics, this statistical property does not imply that all timescales carry the same functional significance. Rather, one can view them as the combined expression of multiple interacting physiological processes operating over different temporal ranges. If so, different timescales may differ in how they relate to cognition and behavior. Consistent with this possibility, we found that the inverted U was present when the pupil signal retained the infraslow band, but not in the ultraslow component alone, and across filter settings reliable negative curvature was only observed when the infraslow band was retained. To our knowledge, this is the first study to demonstrate that the shape of the relationship between pupil-linked arousal and performance depends on the timescale of the pupil fluctuations considered. The specificity to the infraslow range aligns with a growing body of work identifying infraslow fluctuations as central to brain-behavior coupling (S. Palva & Palva, 2018; Watson, 2018). In EEG, both perceptual performance and cortical excitability in a somatosensory detection task depended on the phase of ongoing infraslow fluctuations (Monto et al., 2008). Later work showed that detection errors occurred mostly in the falling phase of these fluctuations (Sihn & Kim, 2022b), and that aberrant propagation direction of infraslow activity predicted behavioral errors (Sihn et al., 2026). Infraslow EEG activity has also been linked to arousal directly, as its phase was coupled to the galvanic skin response, a peripheral marker of sympathetic arousal (Sihn & Kim, 2022a). Moreover, infraslow fluctuations, together with respiration, drive the amplitude of faster EEG rhythms (Väyrynen et al., 2023), consistent with a role in organizing cortical state. Taken together, infraslow fluctuations relate to behavior, to peripheral markers of arousal and to the regulation of faster cortical activity, making this a plausible timescale at which arousal shapes performance.

By contrast, less is known about how infraslow fluctuations are reflected in pupil size, and their relation to behavior (Weiss, Kann, & Wang, 2023). Okun, Steinmetz, Lak, Dervinis, and Harris (2019) found that population spiking rates in the infraslow range correlate with pupil size, and propagation of infraslow activity has been tied to arousal level more broadly (Gu et al., 2021; Raut et al., 2021). More recently, Raut et al. (2025) proposed that arousal is organized as organism-wide traveling waves operating predominantly at infraslow timescales. Specifically, spatiotemporal dynamics across multiple physiological measures could be reconstructed from the pupil signal alone. Behaviorally, Yamashita et al. (2026) recently showed that the direction of baseline pupil change over approximately 10 s, a timescale within the infraslow range, predicted near-term response speed independently of absolute pupil size and time-on-task. Our results extend this behavioral evidence, indicating that, within the current experimental design, the canonical inverted U relationship with perceptual sensitivity depends on pupil fluctuations at this timescale, whereas pupil signals restricted to slower or faster timescales do not show it.

The specificity to the infraslow band may point to a more general principle of how pupil-linked arousal relates to performance. Excluding fluctuations slower than 100 s (0.01 Hz), as we did here, means that the optimum of the inverted U is defined relative to the local range of arousal fluctuations rather than arousal in absolute terms. Within a slowly changing ‘global’ arousal state, optimal performance is reached at intermediate levels of the faster pupil-linked arousal fluctuations occurring within that state. Speculatively, this pattern is consistent with the inverted U behaving as a reference frame that shifts with the organism’s current ‘global’ (i.e., more constant, at least *<* 0.01 Hz) state, such that the optimum falls within the range of arousal fluctuations occurring in the current global state. This is in line with previous work that showed that the inverted U persists after durable pharmacological upregulation of global arousal (Beerendonk et al., 2025). Whereas pharmacological manipulations establish a relatively stable global state, endogenous manipulations such as physical exercise produce global shifts that evolve within a session. This would allow a direct test of whether the optimum of the inverted U tracks the momentary range of arousal fluctuations as the global state changes, rather than shifting only between stable states.

In sum, the shape of the relationship between pupil-linked arousal and performance in the current study depended on the timescale of the pupil fluctuations analyzed, with an inverted U at infraslow timescales and a linear relationship at ultraslow timescales. This does not necessarily mean that slower arousal fluctuations relate to performance linearly. An inverted U may still emerge when a wider range of arousal states is sampled, as observed in mice performing long sessions in which pupil size varied widely (de Gee et al., 2024). In designs with blocks of several minutes separated by breaks, as is common in human studies, ultraslow fluctuations can only be sampled over a limited window, which may cover too narrow a range of arousal for curvature to emerge. If this holds more generally, whether a study observes a linear or curved relationship may depend both on the timescales retained by filtering and detrending and on whether the design samples a wide enough range of arousal at those timescales. Future work could therefore treat timescale as an explicit dimension of pupil-linked arousal, and ask which processes drive pupil fluctuations at each timescale and how they jointly shape behavior.

## Data and code availability

The data and analysis code supporting this study Will be made available upon publication.

## Author contributions

SDvM: Conceptualization, Methodology, Software, Formal analysis, Investigation, Data curation, Visualization, Writing – original draft. MCES: Methodology, Investigation, Validation, Writing – review & editing. SAN: Conceptualization, Resources, Writing – review & editing. JWdG: Writing – review & editing. TS: Supervision, Writing – review & editing. JJF: Supervision, Writing – review & editing. SvG: Conceptualization, Methodology, Supervision, Funding acquisition, Writing – review & editing.

## Acknowledgments

This paper is part of a project that has received funding from the European Research Council (ERC) under the European Union’s Horizon Europe research and innovation programme (grant agreement No. 101044686, HUMANCONSCIOUSNESS). Views and opinions expressed are however those of the author(s) only and do not necessarily reflect those of the European Union or ERC. Neither the European Union nor the granting authority can be held responsible for them.

## Use of generative AI

Claude (Anthropic) was used to assist with language editing and with analysis and figure code. All output was reviewed and verified by the authors.

