## Supplemental Figure 1 for "Decomposing pupil-linked arousal across timescales reveals distinct relationships with performance"


van Mil et al.


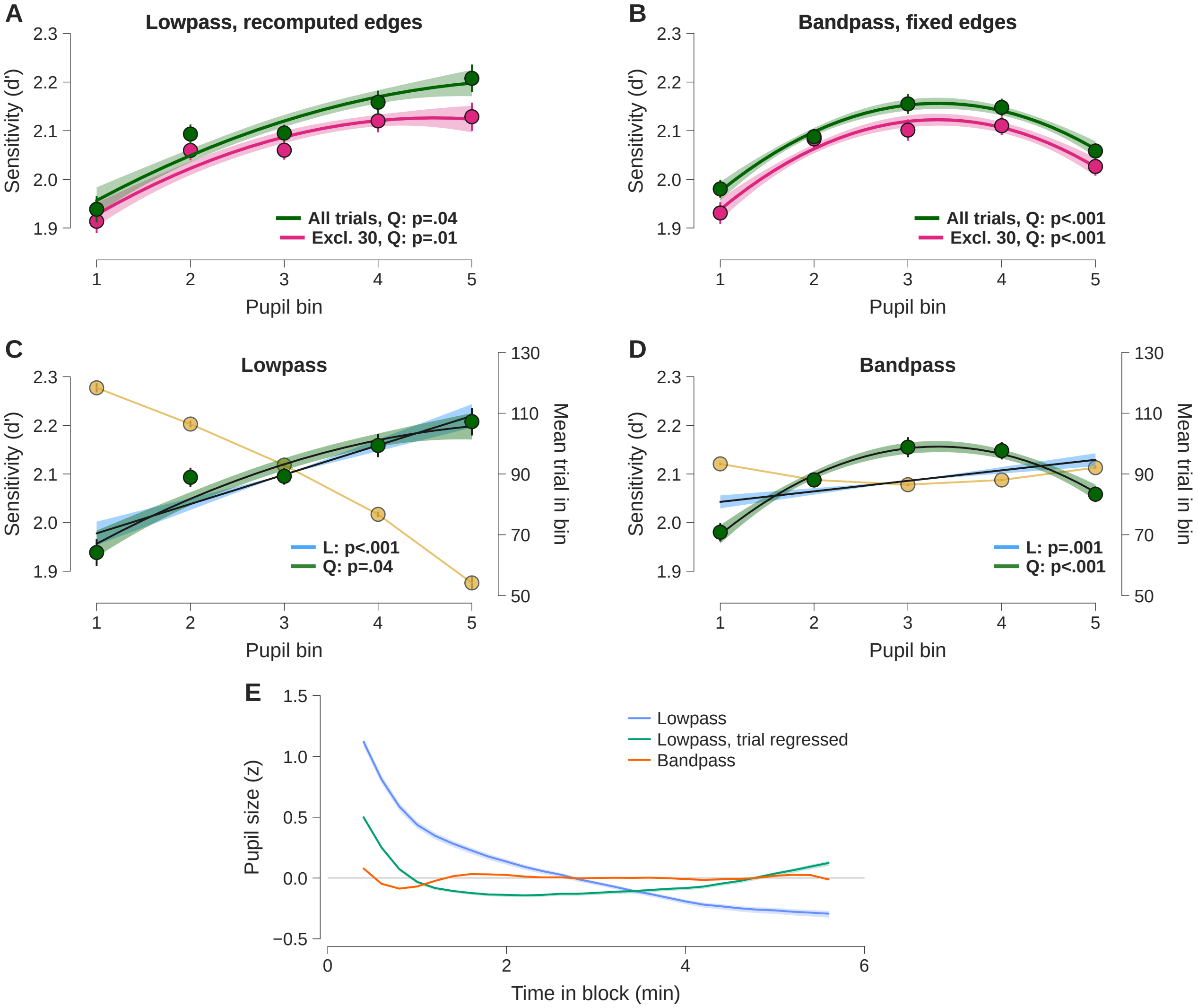


Figure S1: Supplementary analyses of the block-level pupil decline. **(A–B)** Pupil-performance relationship before (green) and after (pink) excluding the first 30 trials of each block. **(A)** Lowpass-filtered pupil, with quantile bin edges recomputed within the reduced dataset, so that the highest bin spans a lower range of pupil values than in the full dataset (cf. Fig. 2F, where edges were fixed). The quadratic coefficient did not differ reliably between the full and reduced dataset (mean difference = 0.005, 95% CI [-0.008, 0.017]; $t(98) = 0.76$, $p = .45$). **(B)** Bandpass-filtered pupil, with bin edges fixed to the full dataset. The quadratic coefficient was negative in both (mean $\beta_2$ = -0.034 in each; both $p < .001$, one-tailed) and did not differ between them (mean difference = 0.001, 95% CI [-0.006, 0.008]; $t(98) = 0.27$, $p = .79$). **(C)** As in Fig. 1B (lowpass), with the gold line (right axis) showing the mean ordinal position within a block of the trials in each bin. **(D)** As in (C), for bandpass-filtered pupil (Fig. 3A), showing minimal difference in trial position between bins. Both panels share the same axis ranges. **(E)** Within-block pupil size for the lowpass-filtered signal (blue), the lowpass-filtered signal with trial number regressed out (green) and the bandpass-filtered signal (orange), averaged across participants. Traces are shown up to approximately the duration of a block in dataset 1, beyond which only dataset 2 contributed; shading indicates $\pm 1$ standard error of the mean. Shading and error bars in (A–D) reflect within-participant standard errors of the mean.
